# CreatiPhage-1.5: An improved DNA language model for bacteriophages

**DOI:** 10.64898/2026.11.29.769972

**Authors:** Hao Ding, Nannan Wu, Tianyi Qiu

**Affiliations:** CreatiPhage Biotechnology Co., Ltd; Institute of Clinical Science, Zhongshan Hospital, Fudan University

**Keywords:** DNA language model, bacteriophage genome, autoregressive pretraining, sequence generation, Engram, attention residuals

## Abstract

We present CreatiPhage-1.5, a 140.27M-parameter autoregressive DNA language model for bacteriophages pretrained on 787,316 viral records spanning 33.06 billion bases. Combining reduced and delayed feed-forward weight decay, a narrower final feed-forward layer and an auxiliary three-base readout eliminated near-zero optimizer momentum in the feed-forward layers and lowered validation loss at matched training steps on the same corpus. On 7,500 held-out genomes, CreatiPhage-1.5 reduced test perplexity to 2.9753, compared with 3.3550 for CreatiPhage-1 and 3.5491 for megaDNA. Frozen representations from CreatiPhage-1.5 achieved the highest five-fold Spearman correlations on *infA* mutational fitness and four bacterial translation-efficiency assays, whereas CreatiPhage-1 scored highest on phage *λ* gene essentiality. Across 1,024 sequences generated per model under a shared sampling protocol, CreatiPhage-1.5 raised median marker-protein structure confidence (ESMFold pLDDT) from 26.05 to 36.06; CheckV assigned 65 generated sequences to its high-quality tier and 220 to medium-quality, with 558 undetermined. Seventy-three CreatiPhage-1.5 sequences recovered a co-directional terminase–portal–major head packaging module, compared with one from CreatiPhage-1, and the highest-confidence generated capsid marker (mean pLDDT 92.21) shared a structural core with the experimentally resolved HK97 gp5 capsid protein.

## 1 Introduction

Autoregressive DNA language models learn genomic organization from nucleotide order, supporting likelihood-based sequence evaluation, representation transfer to experimental measurements of mutation effects and translation, and *de novo* sequence generation. Bacteriophage genomes provide a compact testbed across all three regimes [1]. Earlier phage language models—megaDNA [1] and CreatiPhage-1 (144.50M parameters; released as CreatiPhage-145M [2] and used as the autoregressive initializer of CPDD [3])—were pretrained on 99,429 viral records (4.77 Gbp) drawn mainly from gut metagenomes and dominated by *Caudoviricetes*. Scaling pretraining beyond this pool raises two practical questions: how broader viral sequence diversity affects held-out likelihood, representation transfer and generated genome organization, and whether upper feed-forward layers remain well conditioned over longer optimization horizons.

Here we describe CreatiPhage-1.5 (140.27M parameters), pretrained on a dereplicated corpus of 787,316 phage records (33.06 Gbp). Retraining on this corpus with the earlier optimization recipe produced progressive accumulation of near-zero momentum entries in upper SwiGLU layers despite declining validation loss, motivating targeted changes to feed-forward weight-decay scheduling, final-layer width and multi-base output supervision. We evaluate CreatiPhage-1.5, CreatiPhage-1 and the official megaDNA weights on shared held-out genomes and frozen-representation benchmarks, and analyze 1,024 generated sequences from each CreatiPhage model alongside an archived 1,024-sequence megaDNA collection.

## 2 Results

### 2.1 An expanded corpus and two prediction targets

CreatiPhage-1.5 retains the 13-layer single-nucleotide architecture of CreatiPhage-1, combining periodic global and local sliding-window causal attention, Engram sequence-indexed memory, and learned block attention residuals (Fig. 1a–d). To support packed training windows of 131,072 tokens, the vocabulary adds a fragment marker (`FRAGMENT`) to the six original symbols (`BOS/PAD, A, T, C, G, EOS`). Two readouts supervise the final normalized hidden state: a tied seven-token primary head that predicts the next token and supplies all reported likelihoods, and an auxiliary 64-way head that jointly predicts the next three nucleotides (Fig. 1b,e).

**Figure 1:**
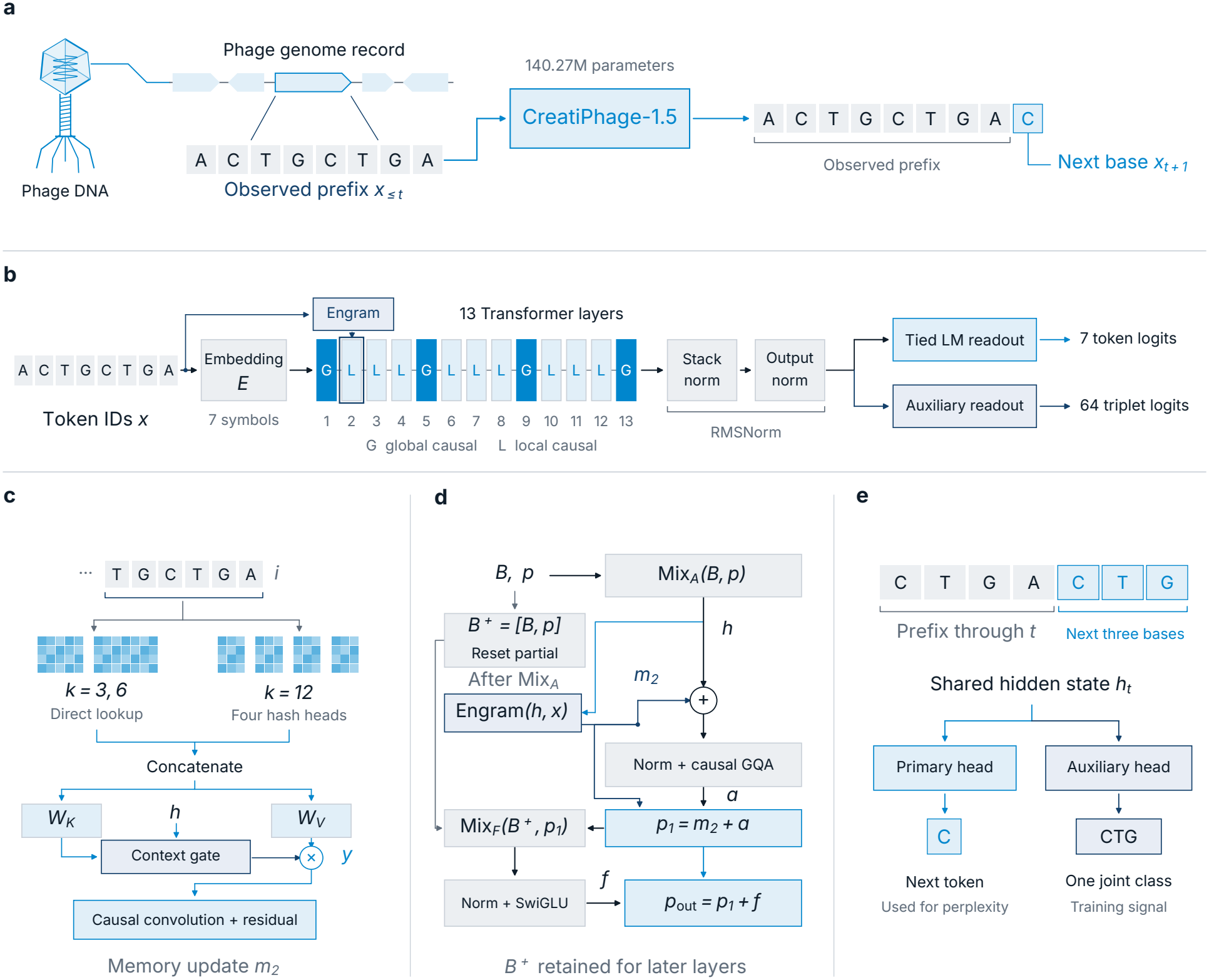
The CreatiPhage autoregressive model. **a**, The model reads the observed prefix (gray) and predicts the next base (blue). The sequence is illustrative. **b**, The layer stack combines local and global causal attention. The primary readout shares weights with the input embedding. **c**, Engram retrieves a representation of the trailing sequence and gates it using the hidden state. **d**, Block attention residuals mix completed block states and the current partial state before the attention and feed-forward sublayers. The example shows layer 2. *B* denotes completed residual blocks, *p* the partial block and *m*_2_ the Engram update. GQA denotes grouped-query attention. **e**, The primary target is the next token. The auxiliary target is one class representing the next three bases. Only the primary head contributes to the reported perplexity. Layout and phage artwork are adapted from the CPDD overview [3].

The expanded training pool comprises 414,901 complete or high-quality core records (19.95 Gbp) and 372,415 medium-quality records (13.11 Gbp), totaling 33.06 Gbp (Table 4; Section 3.1). Core records are presented in full across two passes—once on each strand—whereas segments of medium-quality records fill remaining window capacity without repeating medium-tier bases, yielding a planned exposure of 51.01 billion tokens.

### 2.2 Feed-forward training dynamics and recipe revisions

Whereas earlier six-epoch runs on the 99,429-record corpus showed no inactive SwiGLU units under activation profiling, longer retraining on the 33.06 Gbp corpus with the same optimization recipe produced a rising fraction of near-zero entries (|*m*| *<* 10^*−*30^) in the Muon momentum buffers of the feed-forward projections, even as validation loss continued to decline (Fig. 2a,b; Section 3.2). At step 21,000, near-zero momentum entries averaged 10.56% across layers and concentrated in layers 11, 12 and 13 (25.33%, 34.99% and 23.65%, respectively); among layers 1–10, the largest value was 14.45%, in layer 9.

**Figure 2:**
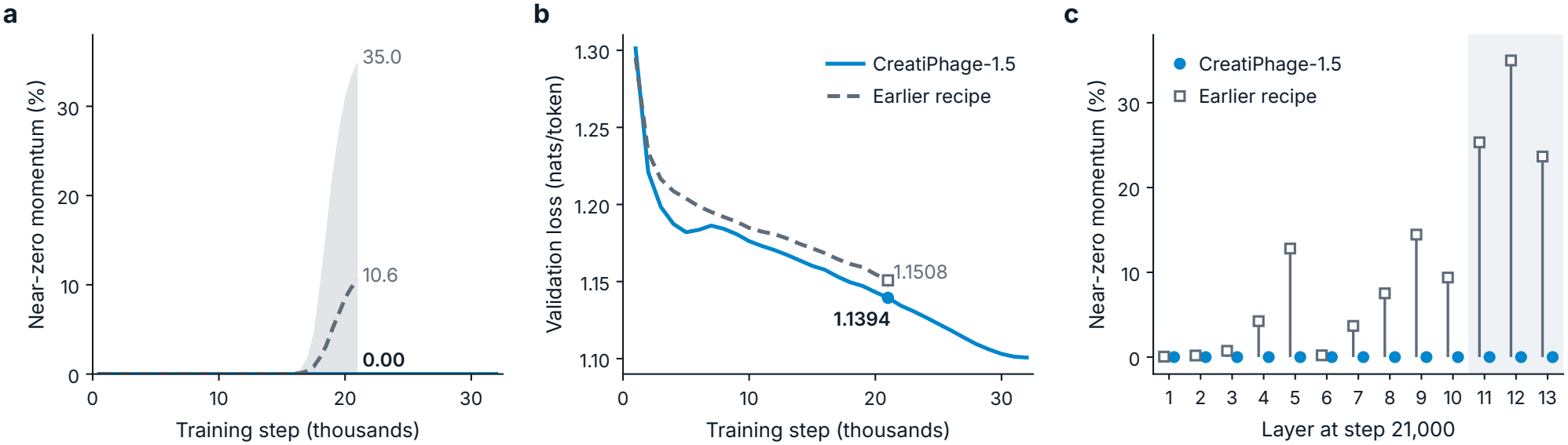
Feed-forward diagnostics during pretraining on the same corpus. **a**, Fraction of momentum entries with absolute value below 10^*−*30^. The solid blue line shows the mean across layers for the revised recipe and the dashed gray line shows the mean for the earlier recipe. The upper edge of each shaded region marks the largest layer fraction at that step. **b**, Next-token cross-entropy on validation batches during training. Symbols mark step 21,000, the last step of the earlier run. **c**, Near-zero momentum at that step in each of the 13 layers. Open squares show the earlier recipe and blue circles show the revised recipe. The shaded strip marks layers 11–13.

To prevent upper-layer momentum collapse, we combined revised feed-forward regularization—lowering peak weight decay from 0.1 to 0.05 and holding feed-forward weight decay at zero for the first 4,000 steps before a 2,000-step linear ramp—with two changes near the readout: narrowing the layer-13 SwiGLU width from 3,776 to 1,920, and adding the 64-way triplet head (loss weight 0.1) so that continuations sharing the same next base supply distinct training gradients (Fig. 1e). With this revised recipe, all 13 layers recorded 0.00% near-zero momentum at step 21,000 (Fig. 2c), and validation cross-entropy decreased from 1.1508 to 1.1394 nats/token. At step 32,400 near the end of training, an independent weight-norm check found an average of 0.73% of units per layer below 1% of their layer’s 90th-percentile norm.

### 2.3 Lower test perplexity and stronger transfer on five bacterial assays

Evaluation on the shared 7,500-genome test split gave perplexities of 2.9753 for CreatiPhage-1.5, 3.3550 for CreatiPhage-1 and 3.5491 for megaDNA, corresponding to reductions of 11.3% and 16.2% relative to the two baselines (Fig. 3a). The model ranking was identical on the 3,000-record validation split (Table 1).

**Table 1:** Predictive evaluations of pretrained checkpoints. The megaDNA column uses official weights and local measurements following the published task definitions. Bold denotes the best point estimate on each row.

| Endpoint | Records or items | CreatiPhage-1.5 | CreatiPhage-1 | megaDNA |
|---|---|---|---|---|
| Validation perplexity ↓ | 3,000 | **2.9944** | 3.3677 | 3.5590 |
| Test perplexity ↓ | 7,500 | **2.9753** | 3.3550 | 3.5491 |
| *infA* fitness, *ρ* | 4,599 | **0.7761** | 0.7302 | 0.5755 |
| Evfratov 20 nt, *ρ* | 11,692 | **0.8097** | 0.7992 | 0.7312 |
| Evfratov 30 nt, *ρ* | 11,889 | **0.7950** | 0.7765 | 0.7219 |
| Ryu translation efficiency, *ρ* | 1,339 | **0.6204** | 0.5758 | 0.5556 |
| DH10B translation efficiency, *ρ* | 1,050 | **0.6613** | 0.6092 | 0.6016 |
| Three-domain classification, AUROC | 1,500 | **0.9960** | 0.9900 | 0.9828 |
| *λ* essentiality, coding AUROC | 62 | 0.7931 | **0.8718** | 0.8025 |
| *λ* essentiality, start AUROC | 62 | 0.7248 | **0.7784** | 0.6849 |
| *λ* essentiality, stop AUROC | 62 | 0.7878 | **0.8676** | 0.8319 |

**Figure 3:**
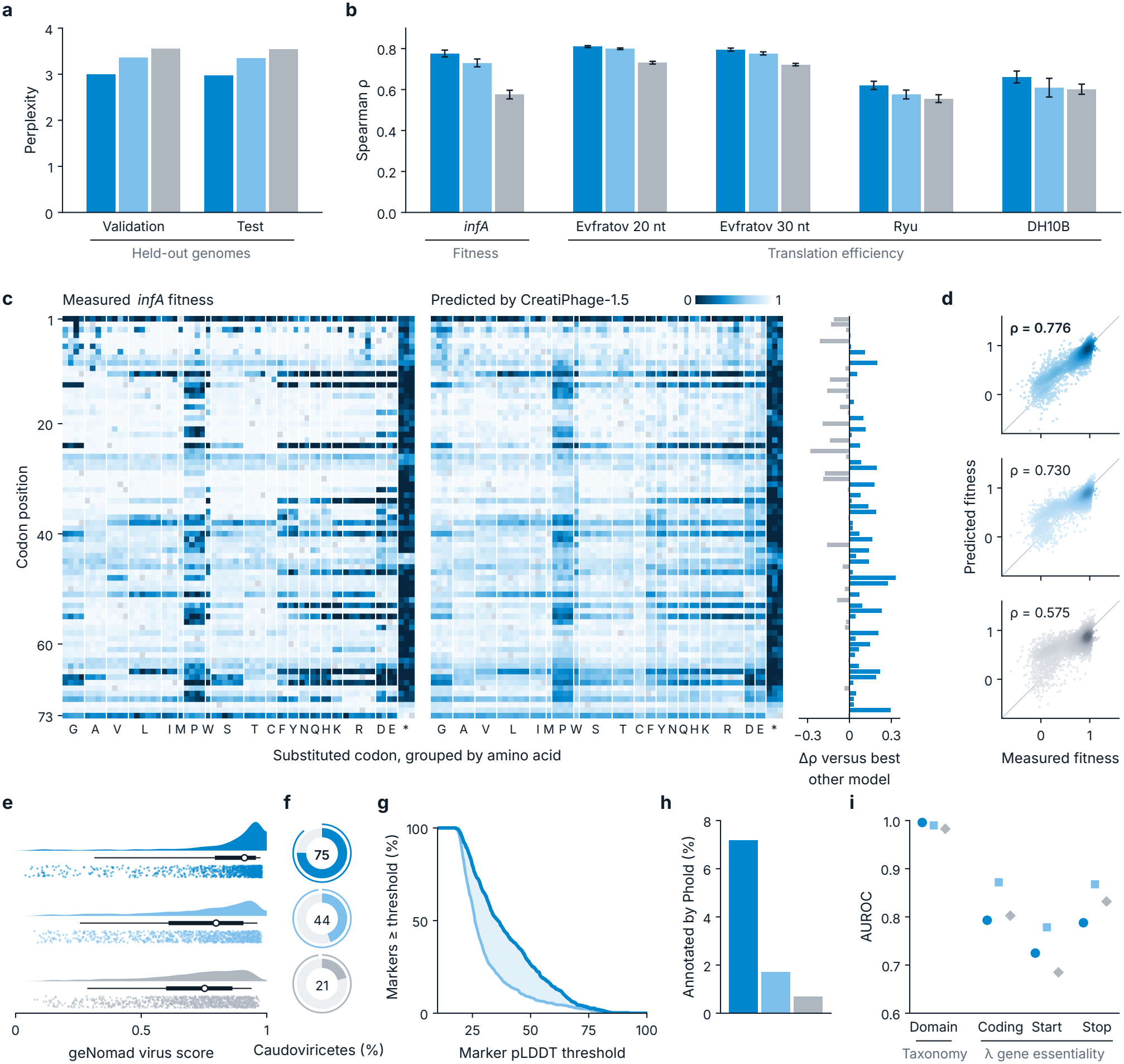
Predictive benchmarks and annotation of generated collections. **a**, Perplexity on the shared validation and test splits. **b**, Mean Spearman correlation for *infA* fitness and four translation measurements. Whiskers indicate one standard deviation across five folds. **c**, Measured *infA* fitness and out-of-fold predictions from CreatiPhage-1.5, by position and substituted codon. Each bar shows the difference in Spearman correlation between CreatiPhage-1.5 and the better-performing baseline at that position. **d**, Predicted versus measured fitness for each model. Each point represents one variant. **e**, geNomad virus scores for all 1,024 sequences per model. The thick bar spans the interquartile range, the thin line spans the 5th to 95th percentiles and the open circle marks the median. **f**, Percentage of generated sequences assigned to *Caudoviricetes*. The outer arc shows the percentage in the reference set. We used 10,000 sampled core records for CreatiPhage-1.5 and the CreatiPhage-1 training split for both other models. **g**, Fraction of marker proteins at or above each ESMFold confidence threshold (600 per CreatiPhage model). For megaDNA, only the median across 188 markers was available. **h**, Predicted proteins assigned a Phold functional category. **i**, AUROC for three-domain classification (1,500 fragments) and for gene essentiality (three scores on the same 62 phage *λ* genes). We evaluated the official megaDNA weights locally. The megaDNA sequences in **e–h** came from an earlier sampling protocol.

On *infA* mutational fitness, mean fold-level Spearman correlation increased from 0.7302 for CreatiPhage-1 and 0.5755 for megaDNA to 0.7761 for CreatiPhage-1.5. Within individual codon positions, CreatiPhage-1.5 exceeded both baselines at 45 of 73 positions (Fig. 3c,d). The largest gain over the stronger baseline occurred at position 48, with correlations of 0.751, 0.421 and 0.292 for CreatiPhage-1.5, CreatiPhage-1 and megaDNA, respectively. At position 67, the median-gain site across all 73 positions (Δ*ρ* = +0.027), the corresponding values were 0.848, 0.821 and 0.615, whereas position 25 showed the largest drop relative to CreatiPhage-1 (0.336, 0.616 and 0.412).

Across the four bacterial translation-efficiency tasks, gains in mean held-out Spearman correlation over CreatiPhage-1 ranged from 0.0105 on the Evfratov 20-nt library to 0.0521 on DH10B (Fig. 3b), and three-domain classification AUROC reached 0.9960 (Table 1). On the 62-gene phage *λ* essentiality panel, however, CreatiPhage-1 achieved the highest AUROC under coding, start and stop perturbations (Fig. 3i).

### 2.4 Taxonomic composition, gene annotation and marker confidence

The two CreatiPhage collections (1,024 sequences each, *>* 1 kb) were generated from uniform-random 4-nt primers at temperature 0.95 up to 96 kb, whereas the 1,024-sequence megaDNA collection came from an archived sampling protocol (Section 3.4). Median geNomad virus scores were 0.9113, 0.7983 and 0.7527 for CreatiPhage-1.5, CreatiPhage-1 and megaDNA, respectively (Table 2; Fig. 3e), with interquartile ranges of 0.793–0.957, 0.609–0.907 and 0.599–0.863.

**Table 2:** Annotation of 1,024 inputs per model. Summary statistics describe each collection. The megaDNA column is our analysis of historical samples from the official checkpoint.

| Endpoint | CreatiPhage-1.5 | CreatiPhage-1 | megaDNA |
|---|---|---|---|
| geNomad score, median over all inputs | 0.9113 | 0.7983 | 0.7527 |
| *Caudoviricetes* (% of all generated inputs) | 75.3 | 44.4 | 21.2 |
| *Caudoviricetes* (% of paired training reference) | 89.2 | 98.1 | 98.1 |
| Training reference | CreatiPhage-1.5 core sample | CreatiPhage-1 training split |  |
| Mean sequence length (kb) | 55.9 | 47.1 | 33.0 |
| Mean predicted genes per input | 71.1 | 55.5 | 51.6 |
| Mean predicted gene length (bp) | 718 | 750 | 548 |
| Marker pLDDT, generated / random medians | 36.06 / 20.52 | 26.05 / 19.21 | 28.62 / 18.49 |
| Phold functional category (% of predicted proteins) | 7.18 | 1.70 | 0.68 |

geNomad assigned 771 of 1,024 inputs from CreatiPhage-1.5 to *Caudoviricetes* (75.3%), compared with 8,924 of 10,000 sampled records from its complete/high-quality training core (89.24%). CreatiPhage-1 and megaDNA produced 455 (44.4%) and 217 (21.2%) *Caudoviricetes* assignments, respectively, against 92,639 of 94,469 records in the CreatiPhage-1 training split (98.06%; Fig. 3f).

Structure-informed annotation with Phold assigned a named functional category to 5,228 of 72,815 predicted proteins from CreatiPhage-1.5 (7.18%, out of 5,312 structural-search hits), compared with 966 of 56,856 (1.70%) for CreatiPhage-1 and 361 of 52,847 (0.68%) for megaDNA (Fig. 3h). Across the CreatiPhage-1.5 collection, 968 of 1,024 sequences contained at least one categorized protein, with medians of 67 predicted proteins and five functional assignments per input. By contrast, sequence-homology annotation of the same CreatiPhage-1.5 collection with PHANOTATE/Prodigal-gv and Pharokka matched 2,404 of 87,928 coding sequences (2.73%; 1,044 via MMseqs2 profile search and 1,360 additional hits via HMMER; median 79 coding sequences per input) to PHROG families, indicating that structure-aware search identifies conserved phage protein families missed by sequence similarity alone. Median ESMFold pLDDT for generated marker proteins was 36.06 for CreatiPhage-1.5, exceeding CreatiPhage-1 by 10.01 points and megaDNA by 7.44 points; 159 of 600 CreatiPhage-1.5 markers reached pLDDT *≥* 50 (26.5%), compared with 51 of 600 for CreatiPhage-1 (8.5%; Fig. 3g).

### 2.5 Whole-record identity and completeness across 1,024 generated sequences

The 1,024 CreatiPhage-1.5 sequences totaled 57,247,519 bases. All 1,024 records were distinct up to reverse complementation, with no whole-record exact match in either the 787,316-record training pool or the 99,429-record CreatiPhage-1 source collection.

CheckV assigned 65 generated sequences (6.35%) to High-quality, 220 (21.48%) to Medium-quality and 181 (17.68%) to Low-quality, while 558 (54.49%) lacked database matches sufficient for completeness estimation (Table 3). Among the 466 sequences with numeric estimates, median predicted completeness was 57.46% (interquartile range 39.85–79.73%).

**Table 3:** CheckV completeness tiers for the full CreatiPhage-1.5 collection. Percentages use all 1,024 input records. Numeric completeness estimates were available for 466.

| CheckV tier | Input records | Share of all inputs (%) |
|---|---|---|
| Complete | 0 | 0.00 |
| High-quality | 65 | 6.35 |
| Medium-quality | 220 | 21.48 |
| Low-quality | 181 | 17.68 |
| Not-determined | 558 | 54.49 |

**Table 4:** Composition of the frozen data pack. Base totals count stored sequence once, before repeated presentation or orientation changes. Median lengths are computed across records within each row. All validation and test records are in the core quality tiers.

| Partition | Records | Bases (Gbp) | Median length (kb) |
|---|---|---|---|
| Training, complete or high | 414,901 | 19.952 | 41.8 |
| Training, medium | 372,415 | 13.111 | 30.3 |
| Validation | 3,000 | 0.145 | 40.5 |
| Test | 7,500 | 0.359 | 40.3 |

### 2.6 Generated records recover a head-and-packaging module

In tailed phages such as SPP1, the genes encoding the terminase large subunit, portal protein and major head protein occur consecutively in the direction of transcription [4]. Phold identified all three proteins in 80 of the 1,024 sequences from CreatiPhage-1.5; the three calls lay on one strand in 76 records and followed the canonical transcription order—terminase, portal, then major head—in 73 (Fig. 4b,e). Generated under the same sampling protocol, CreatiPhage-1 yielded one such ordered module. Retaining the shortest canonical triple when a record contained multiple copies gave a median span of 6.7 kb across the 73 CreatiPhage-1.5 modules (maximum 28 kb; Fig. 4b).

**Figure 4:**
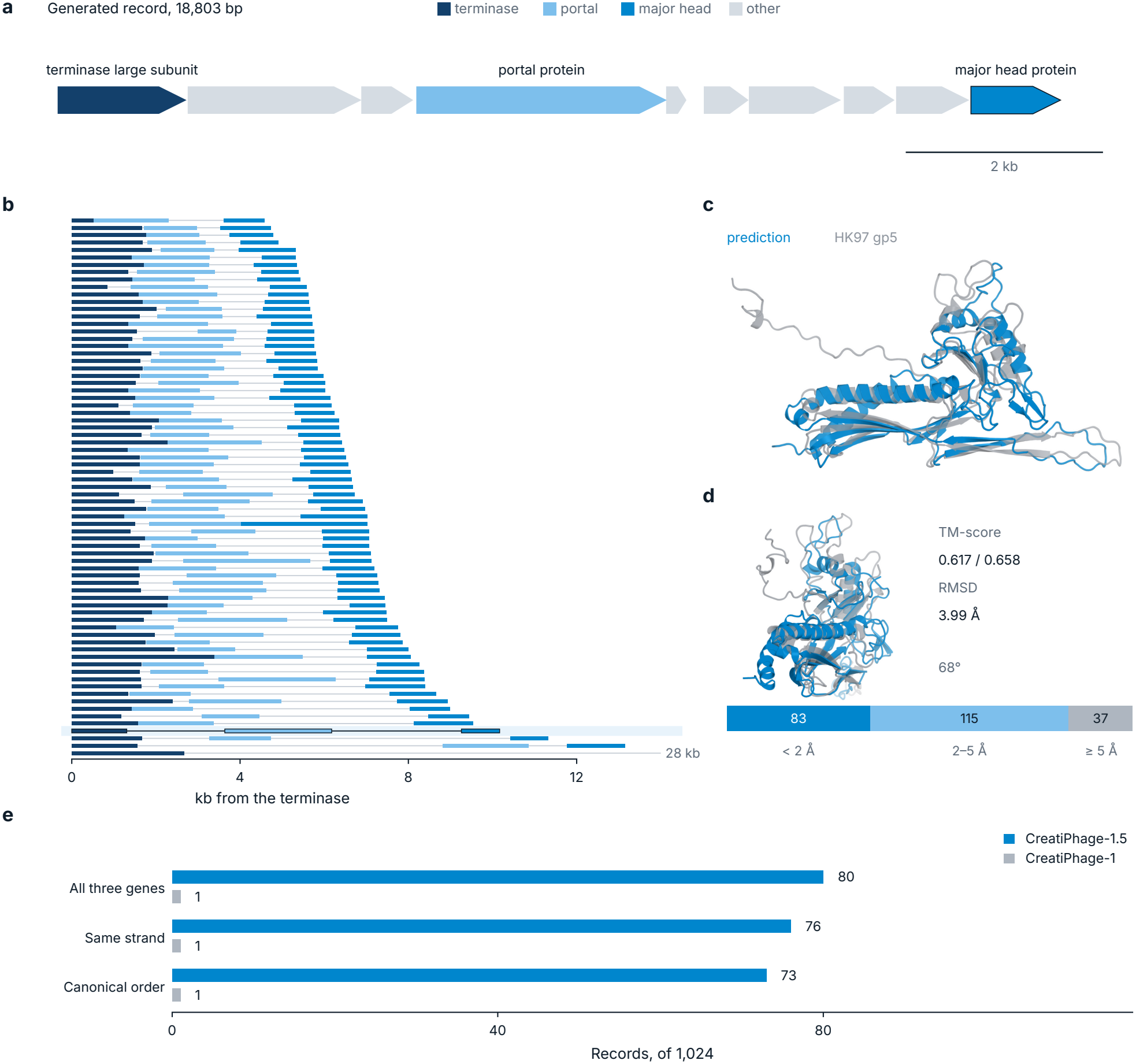
Head-and-packaging order in generated records. **a**, One generated record (18,803 bp), drawn across its packaging module in the direction of transcription. The major head protein is the highest-confidence marker in the CreatiPhage-1.5 set. **b**, Every canonical module from CreatiPhage-1.5, aligned at the terminase and ordered by length. The highlighted row is the module in **a**. One module extends to 28 kb. **c**,**d**, That major head protein (blue) and HK97 gp5 chain A (gray, PDB 1OHG) under one rigid superposition. Panel **d** is rotated 68^*°*^. The bar counts the 235 aligned C*α* pairs within 2 Å, from 2 to 5 Å, and at or beyond 5 Å. **e**, Records, of 1,024, in which Phold called all three proteins, the calls lay on one strand, and the transcription order was terminase, portal, then major head. CreatiPhage-1 was generated with the same protocol.

Figure 4a shows the canonical module from an 18,803-bp generated record containing the highest-confidence marker in the CreatiPhage-1.5 set. This 302-residue major head protein had a mean ESMFold pLDDT of 92.21 (228 residues *≥* 90) and matched a Phold major head-protein family across nearly its full length (*E* = 4.31 *×* 10^*−*40^). We compared the predicted chain with chain A of the experimentally resolved HK97 mature capsid protein gp5 (PDB 1OHG) [5].

TM-align paired 235 residues, covering 77.8% of the 302-residue prediction and 83.9% of the 280 modeled residues in chain A, with TM-scores of 0.617 normalized by prediction length and 0.658 normalized by reference length, and an aligned-pair RMSD of 3.99 Å. Of the 235 paired C*α* atoms, 83 lay within 2 Å and 198 within 5 Å (Fig. 4c,d), supporting a conserved HK97-like capsid fold across the structural core of the generated protein.

## 3 Methods

### 3.1 Corpus construction and evaluation splits

We reconstructed the 99,429-record CreatiPhage-1 collection from the sequence identifiers published with megaDNA [1], retrieving records from GenBank, the Metagenomic Gut Virus catalogue and the Gut Phage Database [6, 7, 8] and extracting the listed proviral intervals. For CreatiPhage-1.5, we assembled an expanded corpus from MetaVR, the two gut catalogues and collections distributed through PhageScope [9, 10]. After viral-confidence, contamination and sequence-quality filtering, we selected representatives by sequence dereplication (skani average nucleotide identity *≥* 99% over *≥* 95% coverage). CheckV Complete and High-quality records formed the core pool, while Medium-quality representatives supplied additional coverage for clusters lacking a core representative.

Sequence-similarity links and viral operational taxonomic units grouped related records prior to holdout partitioning. An audit confirmed zero shared components across the training, validation and test splits. Both new holdouts consist exclusively of core-quality records and had no exact matches in the original CreatiPhage-1 training or validation indexes; training-set membership for the official megaDNA checkpoint is not publicly enumerated.

The two core passes presented each core record once on the forward strand and once as its reverse complement. To fill unused space in the 131,072-token packing windows without repeating medium-tier bases, the packing plan drew segments from 315,503 of the 372,415 medium-quality records, supplying 21.77% of tokens per pass. Core records exceeding the window length and medium-quality fill segments were prefixed with FRAGMENT before BOS (masked in Engram *k*-mer lookups). Stored bases and planned token exposures are reported separately because two-pass presentation changes the latter.

### 3.2 Backbone, readouts and training diagnostics

The 13-layer backbone uses hidden dimension 768, grouped-query attention (12 query heads, 2 key/value heads, QK normalization and rotary position embeddings with *θ* = 10,000; global causal attention at layers 1, 5, 9 and 13, numbered 1–13 from input to readout, and local sliding-window causal attention of 4,096 tokens elsewhere), Engram sequence memory at layer 2 (256-dimensional tables for *k ∈ {*3, 6*}* and four hash heads for *k* = 12) [11], learned block attention residuals of block size 4 [12], and bias-free SwiGLU feed-forward layers. Pretraining ran for 32,440 steps on six GPUs at approximately 1.57M tokens per step (131,072 tokens per rank with gradient accumulation of 2), using FP32 master weights with BF16 autocast, gradient clipping at 2.0, and a 2,000-step warmup followed by cosine decay to 10^*−*8^. Matrix parameters used Muon [13] (peak learning rate 0.02, momentum *β* = 0.95) and remaining parameters used AdamW (peak learning rate 3 *×* 10^*−*4^, *β* = (0.9, 0.95)). Relative to the earlier recipe on the same corpus (uniform weight decay 0.1, SwiGLU width 3,776 in all 13 layers; 144.50M parameters), CreatiPhage-1.5 lowered peak weight decay to 0.05, held feed-forward weight decay at zero for the first 4,000 steps before ramping linearly over 2,000 steps, narrowed layer 13 to SwiGLU width 1,920, and weighted the auxiliary triplet cross-entropy by 0.1 (140.27M parameters).

The primary readout shares the input embedding weights and predicts logits over the seven-symbol vocabulary. At a fixed prefix with predicted probabilities *p*, the cross-entropy gradient with respect to the logits is *p −e*_*y*_, where *e*_*y*_ denotes the one-hot target. At nucleotide positions, `A`, `T`, `C` and `G` supply at most four target-specific gradient directions for that prefix, which we hypothesized left some upper feed-forward units with persistently weak supervision during Muon training. The bias-free auxiliary readout projects the same normalized hidden state to 64 ordered nucleotide triplets, distinguishing continuations that share their immediate next base, and was scored at all positions followed by three nucleotides regardless of reading frame.

In a bias-free SwiGLU unit, let *a* and *b* be the gate and up projections of the input, respectively, and let *ϕ* denote SiLU [14]. The unit activation *z* and its local derivatives are

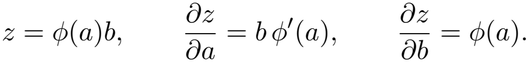

When both projections stay close to zero, each branch attenuates the gradient reaching the other. A gate deep in the negative SiLU tail also has small *ϕ*(*a*) and *ϕ*^*′*^(*a*). In either case, a small activation *z* attenuates the gradient to the unit’s down-projection weights.

The Muon buffer for a single parameter obeys *m*_*s*_ = *βm*_*s−*1_ + *g*_*s*_, with signed gradient *g*_*s*_ and momentum coefficient *β*. We recorded this buffer before orthogonalization of the update [13]. If the gradient is zero over *k* consecutive steps, *m*_*s*+*k*_ = *β*^*k*^*m*_*s*_; small or cancelling gradients likewise shrink the buffer entry. Every 500 steps, we divided the number of entries with |*m*| *<* 10^*−*30^ by the total entries in each projection’s buffer. Let *q*_*ℓ,p*_(*t*) denote this fraction in layer *ℓ* and projection *p* at step *t*. The layer percentage was

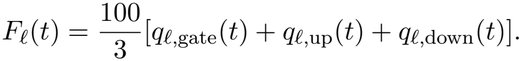

The threshold counts both exact zeros and sufficiently small nonzero values. At each step, the curve in Fig. 2a shows the unweighted mean of *F*_*ℓ*_(*t*) across all 13 layers (including the narrower layer 13 in CreatiPhage-1.5), and the upper band edge marks max_*ℓ*_ *F*_*ℓ*_(*t*). Figure 2c reports the 13 layer values at step 21,000, the final step of the earlier run, numbered from 1 at the input to 13 at the readout as in Fig. 1b.

For the separate weight-norm diagnostic, we averaged the *L*_2_ norms of each hidden unit’s gate row, up row and down column, counted the fraction of units per layer below 1% of that layer’s 90th-percentile unit norm, and averaged across the 13 layers at step 32,400. Whereas the momentum profile reflects recent gradient history at individual buffer entries, this norm ratio tracks cumulative weight shrinkage at the unit level.

### 3.3 Predictive benchmarks

We evaluated the step-32,440 checkpoint of CreatiPhage-1.5, the six-epoch step-23,274 CreatiPhage-1 checkpoint and the official megaDNA weights. Shared contiguous evaluation chunks were at most 32,768 bases. Cross-entropy from the primary readout was pooled over all valid next-base and chunk-end EOS targets before exponentiation, totaling 145,266,880 validation and 359,029,874 test targets.

Following the megaDNA benchmark design [1], we assembled the experimental assay tables from the original studies. Frozen sequence representations concatenated mean-pooled hidden states from layers 4, 8 and 13 (2,304 dimensions) for both CreatiPhage models and used the native three-stage representation (964 dimensions) for megaDNA. For *infA* mutational fitness [15], both Evfratov 5^*′*^-UTR reporter libraries [16], and the Ryu and DH10B translation-efficiency datasets, we fitted ridge regressions on these frozen embeddings and report the mean and standard deviation of Spearman correlations across five held-out folds. In the per-position *infA* analysis, each variant was predicted out of fold while other substitutions at the same codon could appear in its training fold. DH10B measurements (GEO GSE152664) [17] were aligned by locus tag and restricted to the top expression quartile. For the Ryu dataset [18], we paired RNA-seq and ribosome profiling from the native/MG1655 condition (BioProject PRJNA578767), retained the top expression quartile by RNA-seq FPKM (1,339 genes), and computed translation efficiency as ribosome density divided by FPKM. The three-domain logistic probe used 500 fragments per class under stratified five-fold cross-validation, reporting macro one-versus-rest AUROC. We matched the phage *λ* essentiality calls of Piya et al. [19] to the NC_001416.1 annotation (34 essential and 28 nonessential genes) and scored likelihood perturbations across coding windows, start codons and stop codons.

### 3.4 Sequence generation and collection-level annotation

For both CreatiPhage models, we sampled autoregressively from uniform-random 4-nt DNA primers at temperature 0.95 without top-*k* truncation, splitting EOS-delimited contigs from 96,000-token streams until 1,024 sequences strictly longer than 1 kb were collected. The megaDNA comparison used 1,024 archived sequences sampled from the official checkpoint.

Each input record was counted once in geNomad [20], keeping unclassified inputs in the denominator. A *Caudoviricetes* call required the class to appear in the reported lineage after mapping proviral intervals back to parent inputs. The training reference was a random sample of 10,000 core training records for CreatiPhage-1.5 and the 94,469-record training split for CreatiPhage-1 and megaDNA (including the 4,960 validation records yields 97,516 *Caudoviricetes* calls across all 99,429 original records, or 98.08%).

Whole-record exact matching treated forward and reverse-complement strands as equivalent. CheckV v1.1.1 (database v1.5) [21] assigned completeness tiers across all 1,024 CreatiPhage-1.5 sequences, retaining undetermined records in tier shares and summarizing numeric completeness over the 466 estimated records. For sequence-homology annotation of the CreatiPhage-1.5 collection, we ran the gene-calling and PHROG-matching stages of Pharokka v1.7.1 [22] (database v1.4.0 [23]), calling coding sequences with PHANOTATE on 1,021 inputs and Prodigal-gv on the remaining three, and counting each coding sequence matched by MMseqs2 or HMMER once (including PHROG families of unknown function).

Across all three collections, Phold [24] functional coverage was computed over all geNomad-predicted proteins, and ESMFold [25] scored generated geNomad marker proteins alongside length-matched random peptides (generated/random counts: 600/600 for CreatiPhage-1.5, 600/210 for CreatiPhage-1, and 188/188 for megaDNA). For structural comparison, we took the CreatiPhage-1.5 marker with the highest mean pLDDT, verified its folded coordinates and compared it against HK97 gp5 chain A (PDB 1OHG) [5] as a canonical experimental capsid reference. A canonical head-and-packaging module required Phold calls for terminase large subunit, portal protein and major head protein in that transcription order on the same strand; records with multiple copies contributed their shortest canonical triple. TM-align [26] used one C*α* atom per modeled residue of chain A. PyMOL rendered both chains under TM-align’s reference-normalized superposition (coordinate RMSD 4.03 Å; TM-align’s standard unweighted RMSD over the same 235 aligned C*α* pairs is 3.99 Å).

## 4 Discussion

CreatiPhage-1.5 pairs an expanded bacteriophage corpus with targeted modifications to output supervision and upper-layer regularization. Narrowing the layer-13 SwiGLU projection from 3,776 to 1,920 saved more parameters than the 64-way triplet head and seventh token added, reducing total parameters by 4.23 million relative to CreatiPhage-1 (140.27M versus 144.50M, or 2.9%). Held-out test perplexity dropped from 3.3550 to 2.9753, and frozen embeddings improved ranking accuracy on *E. coli infA* mutational fitness and all four bacterial translation-efficiency datasets, while CreatiPhage-1 retained higher AUROCs on the 62-gene phage *λ* essentiality panel.

Comparing the two training recipes on the same 33.06 Gbp corpus isolates the optimization effect of the architectural and regularization changes. At step 21,000, the revised recipe lowered validation cross-entropy from 1.1508 to 1.1394 nats/token and eliminated near-zero momentum entries across all 13 feed-forward layers (Fig. 2), reflecting the combined contribution of delayed and reduced feed-forward weight decay, narrower final-layer width, and three-base output supervision. Beyond training, the auxiliary triplet head also provides local multi-token predictions that could support speculative decoding [27].

At 140.27M parameters, the expanded dataset supplies roughly 236 stored bases and 364 planned token exposures per parameter across two passes—even accounting for evolutionary relatedness across viral clusters and opposite-strand repetition—indicating substantial headroom to scale model capacity on this corpus. Controlled comparisons at fixed data and matched compute budgets will clarify how larger backbones use this broader sequence diversity.

In unconditional generation, CreatiPhage-1.5 tracked the taxonomic composition of its training core much more closely than CreatiPhage-1 (75.3% versus 44.4% *Caudoviricetes*) and achieved higher rates of structure-informed functional annotation (7.18% versus 1.70%) and canonical head-and-packaging module recovery (73 versus one ordered module per 1,024 sequences). While the top-scoring generated capsid marker aligned closely to the experimental HK97 gp5 fold, overall marker confidence remained heterogeneous (median pLDDT 36.06) and 558 of 1,024 sequences lacked sufficiently close CheckV references for completeness estimation. Pairing stronger pretrained phage language models with host- or scaffold-conditioned post-training and experimental synthesis will be required to test biological viability.

## Data and code availability

The public sequence collections used to construct the pretraining corpus and evaluation splits are cited in Section 3.1, and numerical figure data and plotting scripts accompany the manuscript source. Inference and checkpoint-export code is available on GitHub at https://github.com/dhnihaoya/ CreatiPhage-1.5 (Apache-2.0), and pretrained CreatiPhage-1.5 weights are hosted on Hugging Face at https://huggingface.co/dinghhhhhhhhhhhhhhh/CreatiPhage-1.5 (CC BY 4.0).

## Funding

The Shanghai Pioneer Program supported this study (26XF3200200, 26XF3200600).

## Competing interests

The authors declare no competing interests.

## Notes

https://github.com/dhnihaoya/CreatiPhage-1.5

https://huggingface.co/dinghhhhhhhhhhhhhhh/CreatiPhage-1.5

### Competing Interest Statement

The authors have declared no competing interest.

## References

[1] Shao, B. and Yan, J. A long-context language model for deciphering and generating bacteriophage genomes. Nature Communications, 15:9392, 2024. doi: 10.1038/s41467-024-53759-4.

[2] CreatiPhage Biotechnology Co., Ltd. CreatiPhage-145M [pretrained model]. Hugging Face, 2026. URL https://huggingface.co/dinghhhhhhhhhhhhhhh/CreatiPhage-145M.

[3] Ding, H., Wu, N., and Qiu, T. CPDD: Adapting an autoregressive DNA language model for bidirectional phage genome modeling. bioRxiv, 2026. doi: 10.64898/2026.11.07.765118.

[4] Becker, B., de la Fuente, N., Gassel, M., Günther, D., Tavares, P., Lurz, R., et al. Head morphogenesis genes of the Bacillus subtilis bacteriophage SPP1. Journal of Molecular Biology, 268:822–839, 1997. doi: 10.1006/jmbi.1997.0997.

[5] Helgstrand, C., Wikoff, W. R., Duda, R. L., Hendrix, R. W., Johnson, J. E., and Liljas, L. The refined structure of a protein catenane: the HK97 bacteriophage capsid at 3.44 Å resolution. Journal of Molecular Biology, 334:885–899, 2003. doi: 10.1016/j.jmb.2003.09.035.

[6] Benson, D. A., Cavanaugh, M., Clark, K., Karsch-Mizrachi, I., Lipman, D. J., Ostell, J., et al. GenBank. Nucleic Acids Research, 41:D36–D42, 2013. doi: 10.1093/nar/gks1195.

[7] Nayfach, S., Páez-Espino, D., Call, L., Low, S. J., Sberro, H., Ivanova, N. N., et al. Metagenomic compendium of 189,680 DNA viruses from the human gut microbiome. Nature Microbiology, 6:960–970, 2021. doi: 10.1038/s41564-021-00928-6.

[8] Camarillo-Guerrero, L. F., Almeida, A., Rangel-Pineros, G., Finn, R. D., and Lawley, T. D. Massive expansion of human gut bacteriophage diversity. Cell, 184(4):1098–1109.e9, 2021. doi: 10.1016/j.cell.2021.01.029.

[9] Fiamenghi, M. B., Camargo, A. P., Chasapi, I. N., Baltoumas, F. A., Roux, S., Egorov, A. A., et al. Meta-virus resource (MetaVR): expanding the frontiers of viral diversity with 24 million uncultivated virus genomes. Nucleic Acids Research, 54: D801–D812, 2026. doi: 10.1093/nar/gkaf1283.

[10] Wang, R. H., Yang, S., Liu, Z., Zhang, Y., Wang, X., Xu, Z., et al. PhageScope: a well-annotated bacteriophage database with automatic analyses and visualizations. Nucleic Acids Research, 52:D756–D761, 2024. doi: 10.1093/nar/gkad979.

[11] Cheng, X., Tian, R., Zeng, W., Dai, D., Chen, Q., Wang, B., et al. Conditional Memory via Scalable Lookup: A New Axis of Sparsity for Large Language Models. 2601.07372, 2026. URL https://github.com/deepseek-ai/Engram.

[12] Kimi Team, Chen, G., Zhang, Y., Su, J., Xu, W., Pan, S., et al. Attention Residuals. 2603.15031, 2026. URL https://github.com/MoonshotAI/Attention-Residuals.

[13] Jordan, K. Muon: An optimizer for hidden layers in neural networks, 2024. URL https://kellerjordan.github.io/posts/muon/.

[14] Shazeer, N. GLU Variants Improve Transformer. 2002.05202, 2020.

[15] Kelsic, E. D., Chung, H., Cohen, N., Park, J., Wang, H. H., and Kishony, R. RNA Structural Determinants of Optimal Codons Revealed by MAGE-Seq. Cell Systems, 3(6):563–571.e6, 2016. doi: 10.1016/j.cels.2016.11.004.

[16] Evfratov, S. A., Osterman, I. A., Komarova, E. S., Pogorelskaya, A. M., Rubtsova, M. P., Zatsepin, T. S., et al. Application of sorting and next generation sequencing to study 5′-UTR influence on translation efficiency in Escherichia coli. Nucleic Acids Research, 45:3487–3502, 2017. doi: 10.1093/nar/gkw1141.

[17] Espah Borujeni, A., Zhang, J., Doosthosseini, H., Nielsen, A. A. K., and Voigt, C. A. Genetic circuit characterization by inferring RNA polymerase movement and ribosome usage. Nature Communications, 11:5001, 2020. doi: 10.1038/s41467-020-18630-2.

[18] Ryu, M.-H., Zhang, J., Toth, T., Khokhani, D., Geddes, B. A., Mus, F., et al. Control of nitrogen fixation in bacteria that associate with cereals. Nature Microbiology, 5:314–330, 2020. doi: 10.1038/s41564-019-0631-2.

[19] Piya, D., Nolan, N., Moore, M. L., Ramirez Hernandez, L. A., Cress, B. F., Young, R., et al. Systematic and scalable genome-wide essentiality mapping to identify nonessential genes in phages. PLOS Biology, 21:e3002416, 2023. doi: 10.1371/journal.pbio.3002416.

[20] Camargo, A. P., Roux, S., Schulz, F., Babinski, M., Xu, Y., Hu, B., et al. Identification of mobile genetic elements with geNomad. Nature Biotechnology, 42(8):1303–1312, 2024. doi: 10.1038/s41587-023-01953-y.

[21] Nayfach, S., Camargo, A. P., Schulz, F., Eloe-Fadrosh, E., Roux, S., and Kyrpides, N. C. CheckV assesses the quality and completeness of metagenome-assembled viral genomes. Nature Biotechnology, 39:578–585, 2021. doi: 10.1038/s41587-020-00774-7.

[22] Bouras, G., Nepal, R., Houtak, G., Psaltis, A. J., Wormald, P.-J., and Vreugde, S. Pharokka: a fast scalable bacteriophage annotation tool. Bioinformatics, 39:btac776, 2023. doi: 10.1093/bioinformatics/btac776.

[23] Terzian, P., Olo Ndela, E., Galiez, C., Lossouarn, J., Pérez Bucio, R. E., Mom, R., et al. PHROG: families of prokaryotic virus proteins clustered using remote homology. NAR Genomics and Bioinformatics, 3:lqab067, 2021. doi: 10.1093/nargab/lqab067.

[24] Bouras, G., Grigson, S. R., Mirdita, M., Heinzinger, M., Papudeshi, B., Mallawaarachchi, V., et al. Protein structure-informed bacteriophage genome annotation with Phold. Nucleic Acids Research, 54:gkaf1448, 2026. doi: 10.1093/nar/gkaf1448.

[25] Lin, Z., Akin, H., Rao, R., Hie, B., Zhu, Z., Lu, W., et al. Evolutionary-scale prediction of atomic-level protein structure with a language model. Science, 379(6637):1123–1130, 2023. doi: 10.1126/science.ade2574.

[26] Zhang, Y. and Skolnick, J. TM-align: a protein structure alignment algorithm based on the TM-score. Nucleic Acids Research, 33:2302–2309, 2005. doi: 10.1093/nar/gki524.

[27] Leviathan, Y., Kalman, M., and Matias, Y. Fast inference from transformers via speculative decoding. In Proceedings of the 40th International Conference on Machine Learning, volume 202, pages 19274–19286. PMLR, 2023.

